# Paleolithic selection and mammalian evolution at a GLP-1 receptor residue

**DOI:** 10.64898/2026.12.30.776958

**Authors:** Massimo Mezzavilla, Nicole Marcati, Roberto Pili, Francesca Carollo, Hélios Delbrassine, Serena Facchetti, Ludovica Leo, Aline Biczkowski, Mahesh M. Umapathisivam, Han Sun, Lu Zhang, Nishaben M. Patel, Matthew J. Neville, Giulia Mengato, María Ybarra Sanchez, Riccardo Perrone, Benedetta Gelmetti, Giorgia Peca, Laura Musumeci, Ottavia Cannatella, Francesco Potì, Michael Ristow, Eugenia Polverini, Timo D. Müller, Fredrik Karpe, Sivaraj Sivaramakrishnan, Anna L. Gloyn, Aaron Novikoff, Riccardo Percudani, Luca Pagani, Elisa Araldi

**Author notes:** Equal contribution (Massimo Mezzavilla, Nicole Marcati, Roberto Pili, Luca Pagani, Elisa Araldi).

## Abstract

Glucagon-like peptide-1 receptor agonists have transformed the treatment of obesity and type 2 diabetes, yet the evolutionary origins of genetic variation influencing their therapeutic efficacy remain largely unexplored. Here we reconstruct the evolutionary history of a common missense variant in the glucagon-like peptide-1 receptor (GLP1R), Gly168Ser (rs6923761), previously associated with differential responses to incretin-based therapies. Using ancient and contemporary human genomes, we identify evidence consistent with positive selection in ancestral West Eurasian populations approximately 45,000–38,000 years ago, followed by a relaxation of selective pressure. Comparative analyses across 236 placental mammals identify the position homologous to human GLP-1R residue 168 as one of the strongest signals of directional amino-acid evolution in the receptor, favouring the same serine state that increased in frequency in Paleolithic humans. In rodents, this amino-acid state is associated with greater adult body mass after accounting for phylogenetic relatedness. Functional analyses reveal lower pancreatic islet GLP1R transcript abundance in Paleolithic haplotype homozygotes, reduced Gs and β-arrestin recruitment upon introduction of G168S into the ancestral receptor, and enhanced tirzepatide-induced internalisation following agonist washout at the Paleolithic receptor relative to the reference receptor. Additional analyses of human metabolic physiology further suggest differences in postprandial responses. Together, our findings uncover an unexpected connection between mammalian life-history evolution, recent human adaptation and contemporary variation in a major therapeutic target, highlighting the evolutionary dimension of human pharmacogenetic diversity.

## Introduction

### The genetic basis of GLP-1RAs sensitivity

Glucagon-like peptide-1 receptor agonists (GLP-1RAs) have revolutionized the treatment of Type 2 Diabetes Mellitus (T2D) and obesity. They primarily improve glycemic control, slow down gastric emptying, and target neural centers to promote satiety^1^. Nevertheless, substantial inter-individual variability in therapeutic efficacy remains a major clinical challenge. While some patients experience profound metabolic benefits, others exhibit a markedly attenuated response despite comparable treatment adherence and baseline clinical characteristics. Host genetics has emerged as an important contributor to GLP-1RA responsiveness^2–4^. However, the evolutionary processes that generated and shaped the distribution of such variation remain largely unexplored.

Among the GLP1R variants implicated in interindividual variability in response to incretin-based therapies, the common missense variant rs6923761, resulting in a Gly168Ser (G168S) substitution in the glucagon-like peptide-1 receptor (GLP-1R), has attracted particular attention. Although carriers of the Ser168 allele have shown reduced glycaemic responses to GLP-1RAs^5^, other studies have reported greater weight loss following liraglutide or semaglutide treatment^6–8^ and reduced beta-cell responsiveness to exogenous GLP-1^9^. This apparent dissociation between glycaemic and weight-related outcomes raises the possibility that naturally occurring variation in GLP-1R differentially influences distinct components of nutrient-dependent physiological regulation.

Notably, the rs6923761-A allele (derived mutation) has a high frequency (0.34, according to GnomAD Version 4.2.1) in present-day Europeans and at 0.14 in South Asian, at 0.06 in Africans and around 0.01 in East Asian.

Such geographical differentiation raises the question of whether historical selective pressures contributed to the present-day distribution of this pharmacogenetically relevant variant.

Here, we reconstruct the evolutionary history of G168S using ancient and contemporary human genomes and investigate its evolutionary significance across placental mammals. By integrating population genomics, comparative evolutionary analyses, human pancreatic islet transcriptomics, receptor pharmacology and human metabolic physiology, we identify a parallel between the recent evolutionary history of GLP1R in humans and its diversification across mammals. Our findings provide an evolutionary perspective on naturally occurring variation in a receptor that has become a major therapeutic target in contemporary medicine.

## Results

As a preliminary screening, we formally tested the mutation for possible signatures of selection in contemporary populations using the PBS score^10^, a statistic aimed at highlighting non random population-specific accelerations in the genetic drift, which placed rs6923761 in the top 6% of most differentiated SNPs (empirical ranking=0.94) in West Eurasians when using as control East Asian and as outgroup Sub-Saharan Africans (**Figure 1A, black and blue pie charts**).

**Figure 1:**
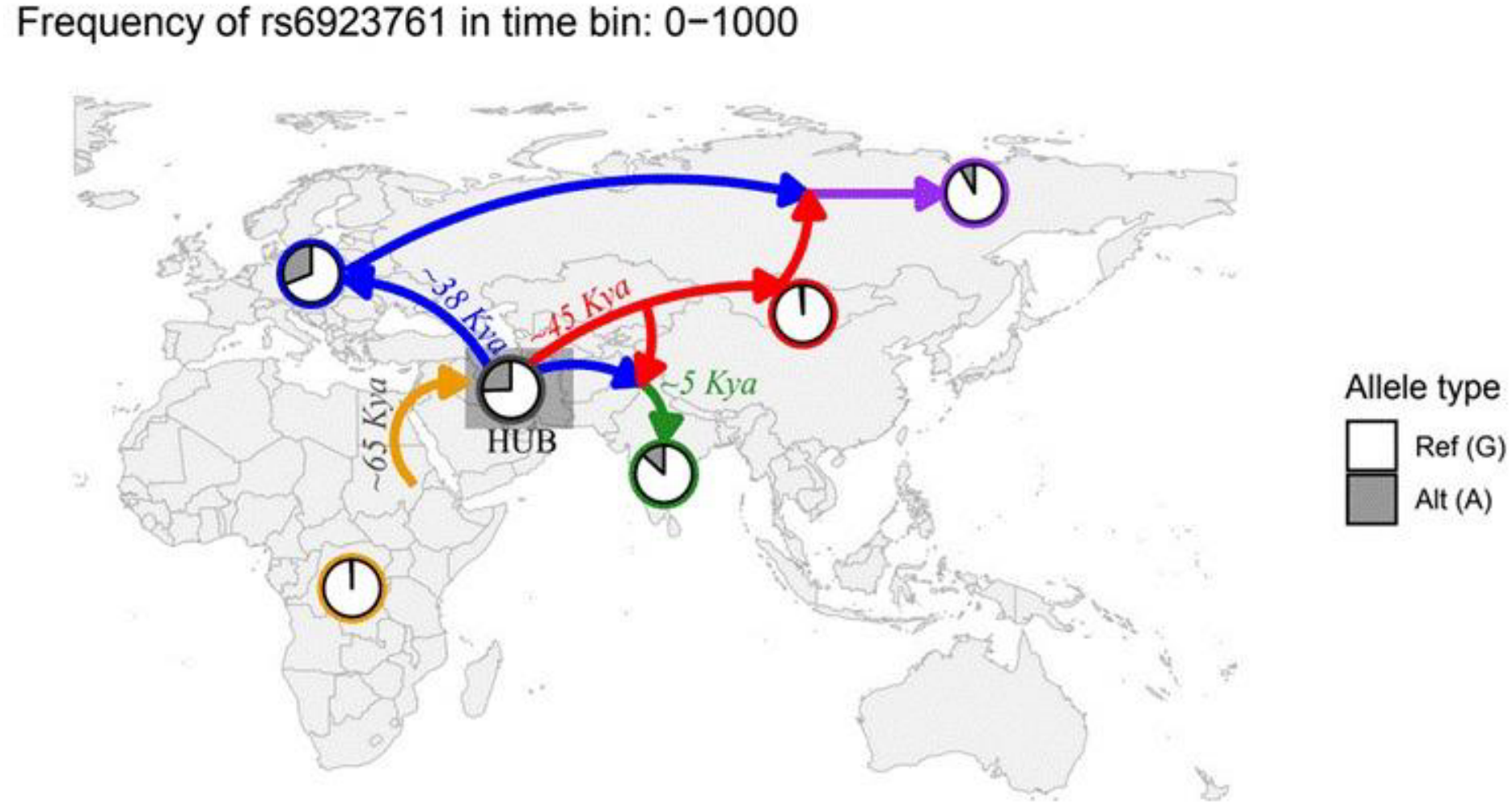
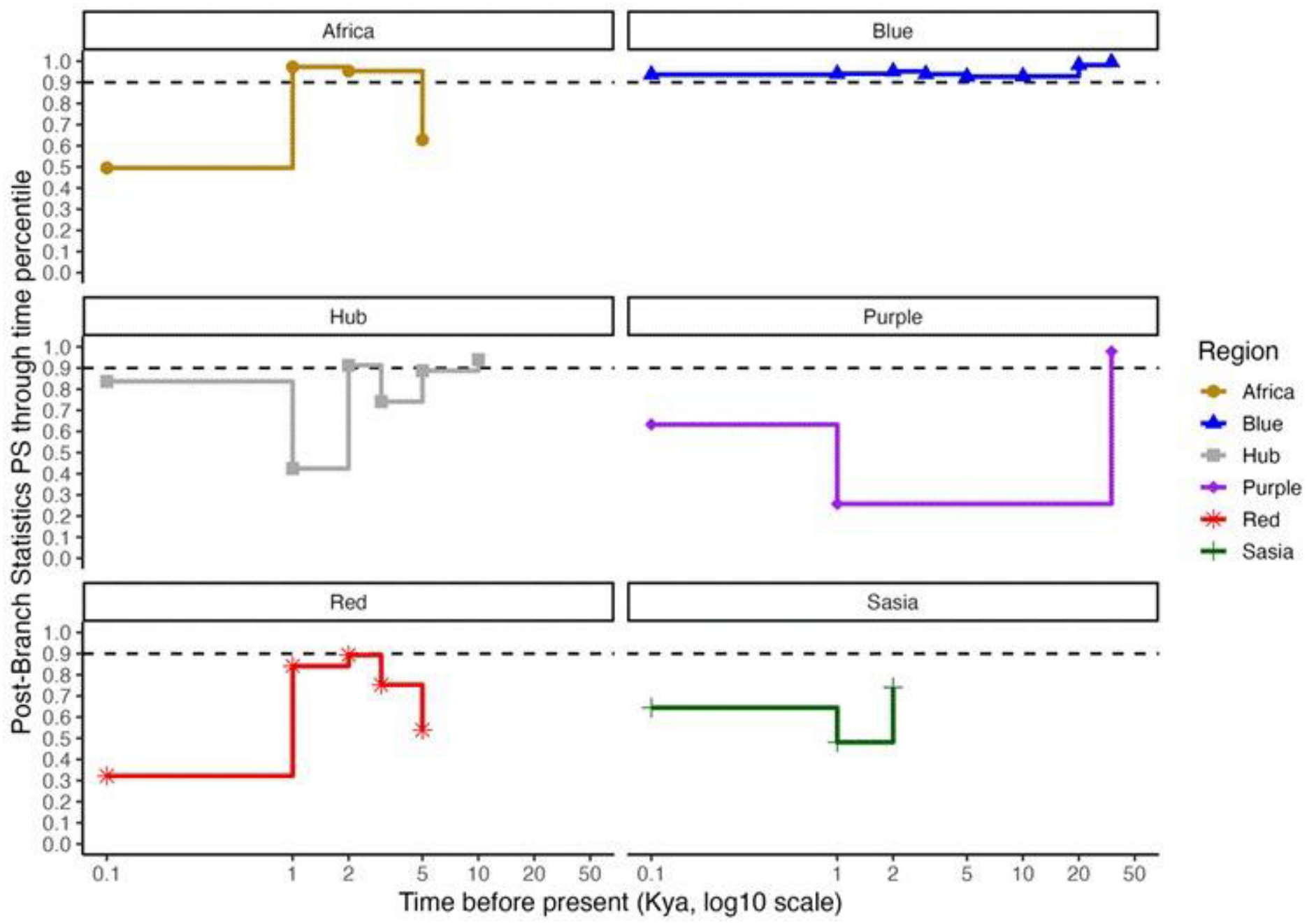
Allele frequency of rs6923761 in worldwide human populations. **a.** The frequency of the rs6923761-A allele (grey) is reported for continental-level populations along with the migration routes that characterized the migration out of Africa and subsequent population splits during the Paleolithic (the purple pie-chart includes Siberian and Native American samples). **b.** Empirical ranking (y-axis) of mutation using the PBS test (Population: East Asian, Sub-Saharan African) and matched genomic controls at the specified time-bins (x axis).

Therefore, we sought to find out the time and dynamics of the evolutionary events that led to this present state, by leveraging an explicit evolutionary framework, ancient DNA, simulations, paleoclimate data and phenotype information available from the UK Biobank and Oxford Biobank.

### Analyses of selection through time: a story taught by aDNA

Leveraging aDNA, we observed that the frequency unevenness of the rs6923761-A, G168S allele (high in West Eurasia and low everywhere else) is observed also in the past, all the way back to the Paleolithic (20-40 kya, kilo years ago) (**Supplementary Figure 1**), as well as the related PBS signal computed on the same time bins (**Figure 1b**). Notably, the mutation is found to be an outlier in terms of allele frequency in West Eurasians already at 40 Kya, just after the time when the populations ancestral to present-day West (blue) and East (red) Eurasians separated within a population hub (grey) located somewhere on the Persian Plateau (**Figure 1a**)^11^. After this time, subsequent admixtures occurred in ancient Siberians (ancestors of Native Americans, purple) around 30 kya, and in South Asians (green) around 5 kya.

Under this paleolithic population scenario, we can therefore hypothesize that the mutation, which was absent in the African progenitors that migrated out of Africa (yellow, in **Figure 1a**) and in the ancestors of East Asians (red, Figure 1A), must have occurred in the time elapsed between the exit of the latter from the population hub at around 45 kya and the dispersal of the West Eurasian populations (blue) outside of the hub, 38kya^11,12^ and raised to high frequencies shortly after that. Additional support for this hypothesis comes from the estimated mutation age, with an upper limit of around 53 kya, reported by GEVA^13^. In addition, and fast-forward in time, SDS, a test for signatures of recent selective sweeps, identified rs6923761 as under selection along with 8 other nearby loci in British individuals in the last 2000-3000 years (see Methods).

### Haplotype context

The haplotype context of the rs6923761 locus was analysed using Haplostrips^14^, which confirmed the specificity to the West Eurasian (blue) populations, pointing to an ancient haplotype, rare in West African individuals and absent in hunter-gatherer Africans (Biaka, Mbuti, San) as the most likely background for the mutation to have arisen (**Figure 2, Supplementary Figure 2**). Notably, this haplotype was not observed in any of the Neanderthal genomes available to date, ruling out an archaic contribution after the expansion out of Africa (archaic introgression) as a possible source for the observed scenario.

**Figure 2.**
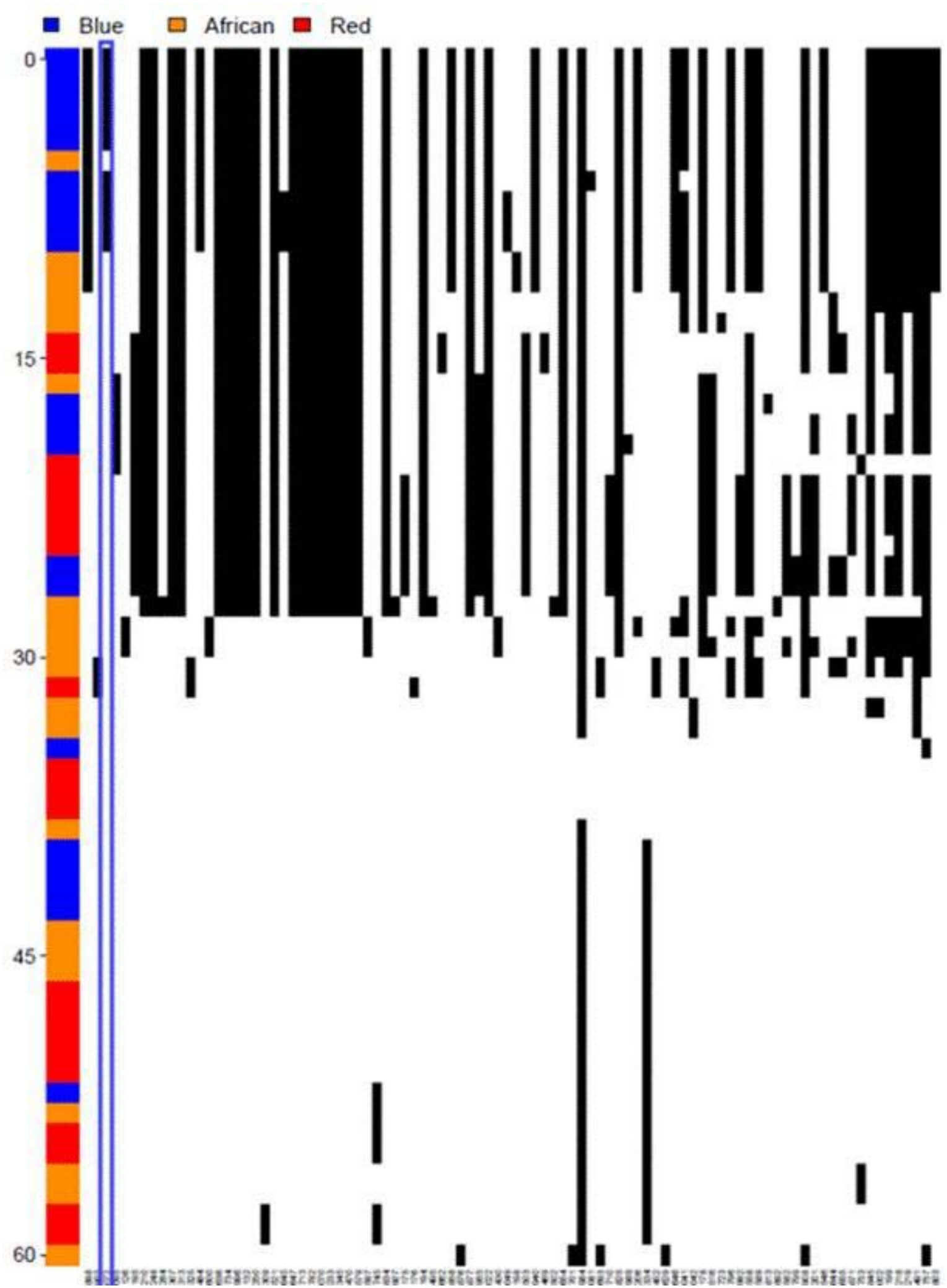
Haplotype context of the rs6923761 locus (blue column). The chr6:39033897-39048804 region is displayed for 20 African (yellow), 20 East Asian (Red) and 20 West Eurasian (Blue) haploid individuals (rows). For each genomic position reported at the bottom of the figure (columns), derived alleles are depicted in black. Carriers of the rs6923761-A allele, in black within the blue frame, are characterized by an extended haplotype which is present also in an African individual (the first orange bar from the top), although, as expected, it lacks the rs6923761-A allele, which is the hypothesized background where the mutation of interest might have occurred.

### Simulations testing selection history

To assess whether a putative sudden increase in frequency from 0 to 30% between 45kya and 38kya could be compatible with neutral drift or whether positive selection had to be invoked, we performed forward-time simulations using simuPOP Version 1.1.11^15^ and considering the human demography inferred from ancient and modern genomes. Genetic drift alone could not explain the observed rise in allele frequency in just 9000 years. Conversely, a selection coefficient (s) between 0.03 and 0.05 (**Supplementary Figure 3**) is needed when considering a low effective population size (Ne=1000, estimated with HapROH^16^ from Paleolithic West Eurasian genomes) or a slightly higher one (Ne=3000, estimated with MSMC2^17^ from present day European genomes for the same time window) are taken into account for the considered period (**Supplementary Figure 4**), respectively. When introducing realistic changes in genetic population size inferred with MSMC2 (**Figure 3**), perhaps even more surprisingly, we discovered that positive selection for the mutation needs to abruptly cease after 38 kya, leaving it to genetic drift alone for the mutation not to overshoot the observed allelic frequency at subsequent time bins. We also investigated a scenario where selection lasted until 10 Kya, showing that a selection coefficient of 0.0035 is necessary to reach the observed frequency of 30% in European populations (**Supplementary Figure 5**) and, also in this case, selective pressures must stop to avoid overshooting the observed allele frequency in present day populations.

**Figure 3.**
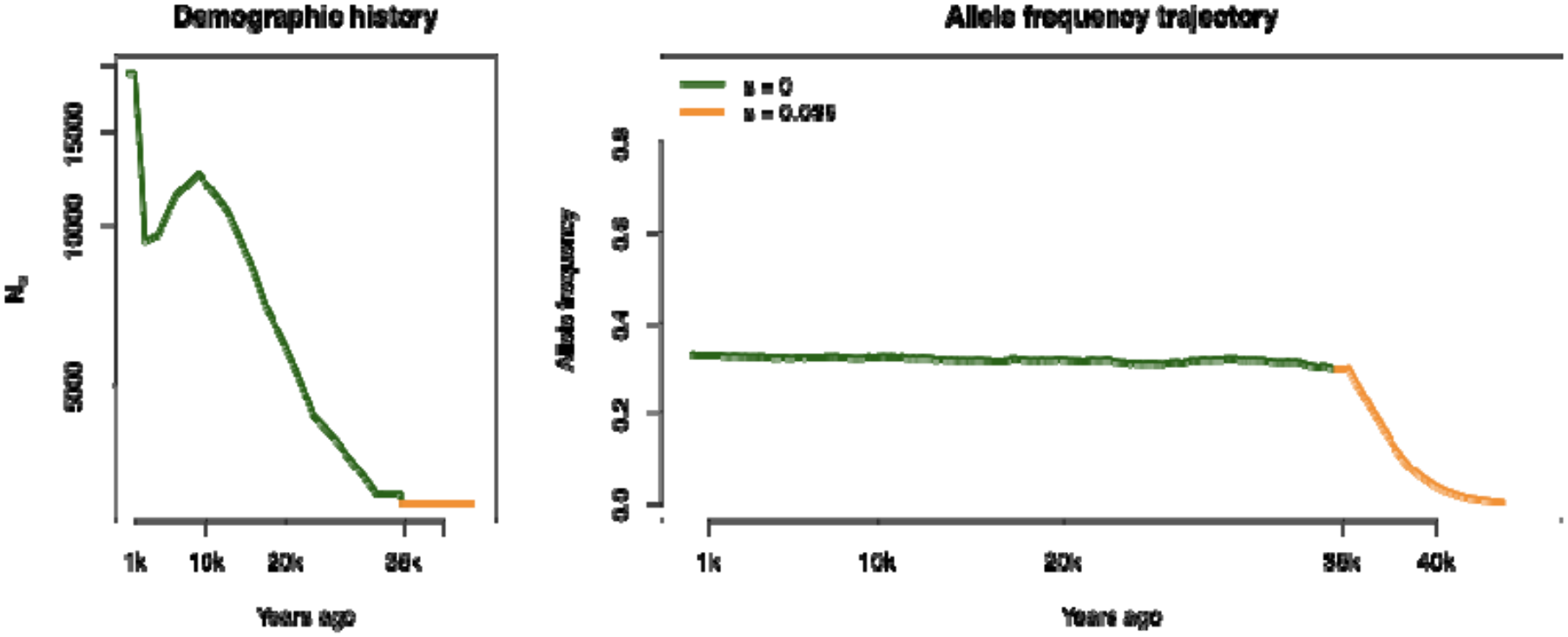
Simulation Framework and results. On the left, we observe the simulated demography as inferred from MSMC data: orange indicates the time segment when selection operates, and green indicates the time segment when selection stops. On the right is the simulated allele frequency trajectory; we can observe that at the average level, to reach a frequency of 33%, the one observed in present day Europeans, we need a selection coefficient of at least 0.035; then, to keep the allele frequency stable, we can simply maintain neutrality for the last 35Kya from a frequency of 0.33, showing that neutral drift (s=0, green line) is the only possible scenario to maintain the allele at the observed frequency (0.33) through all time bins.

Each scenario was replicated 1000 times. The simulated locus has a mutation rate of 1.25e-8. The model of selection was additive, where the heterozygotes had an increase in fitness of *s,* the homozygotes had an increase in fitness of 2\**s*, and the populations simulated had an equal sex ratio and were characterised by random mating.

### Evolutionary drivers for selection

To understand possible drivers for the discovered selective pressure, we followed two possible trails: one about dietary choices and the other about climate change.

Firstly, we looked for changes in climatic/environmental pressures by contrasting the range (min-max) of 22 paleoclimate variables^18^ estimated in the hub region (the broader Persian Plateau, where we hypothesize the selective event to have taken place)^11^ for every 2000 years during the selective sweep (46-38kya) and for the subsequent 8kya (38-30kya).

We found statistically significant differences for most of them between the two epochs (Bonferroni P-value < 0.05), pointing to an overall climate stabilization (reduction in precipitation and temperature ranges, and in overall ecosystemic productivity) in the millennia that followed the selection event, albeit each climate variable contributed with just a small effect size (**Figure 4**).

**Figure 4.**
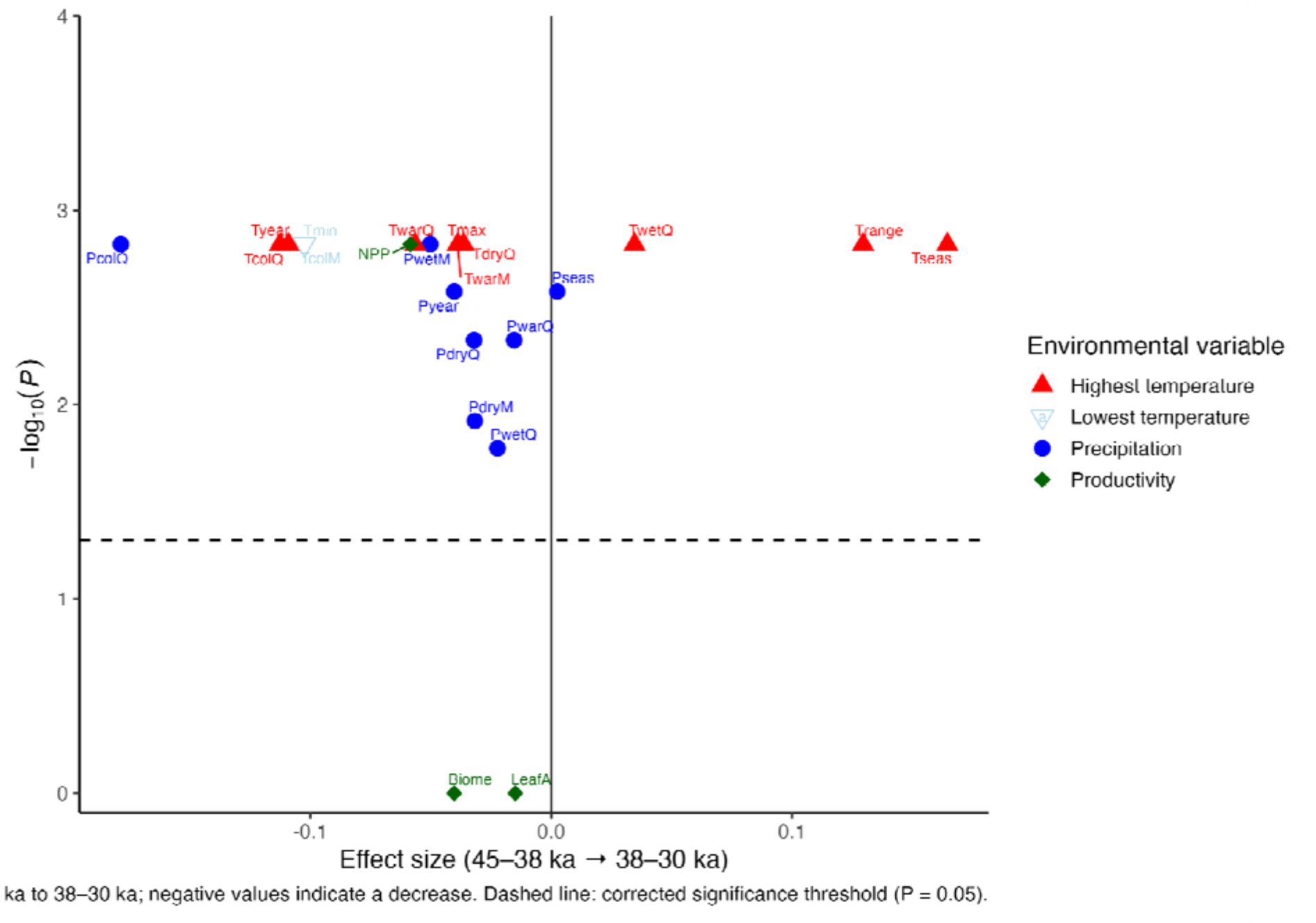
Effect size and p-value of differences in paleoclimate variable ranges between the epoch of the putative selective event (46-38 kya) and the following 8 kya (38-30 kya). Positive effect sizes indicate an increase, whereas negative effect sizes indicate a decrease in the parameters.

Secondly, when investigating food consumption as a possible driver of adaptation, we failed to find any significant association between food preference/dietary habits and the genotype of rs6923761 in 350k UK Biobank participants after correcting for biological sex, age and BMI, even though SDS identified the SNP as being under recent positive selection^19^.

### Directional evolution towards Ser168 across mammals

The inferred selective history of G168S in humans prompted us to investigate whether the evolutionary significance of this amino-acid substitution extended beyond our species. We therefore examined GLP-1R sequence variation across 236 placental mammals, encompassing lineages with diverse ecological, nutritional and life-history strategies.

Amino-acid positions were defined relative to the human GLP-1R reference sequence using a multiple sequence alignment of mammalian orthologues. Mapping amino-acid states onto the mammalian phylogeny revealed a non-uniform distribution of residues at this position across mammalian orders. Ser168 was present in all sampled species of Carnivora and Pholidota, as well as in a subset of rodents and bats (**Figure. 5a**).

**Figure 5:**
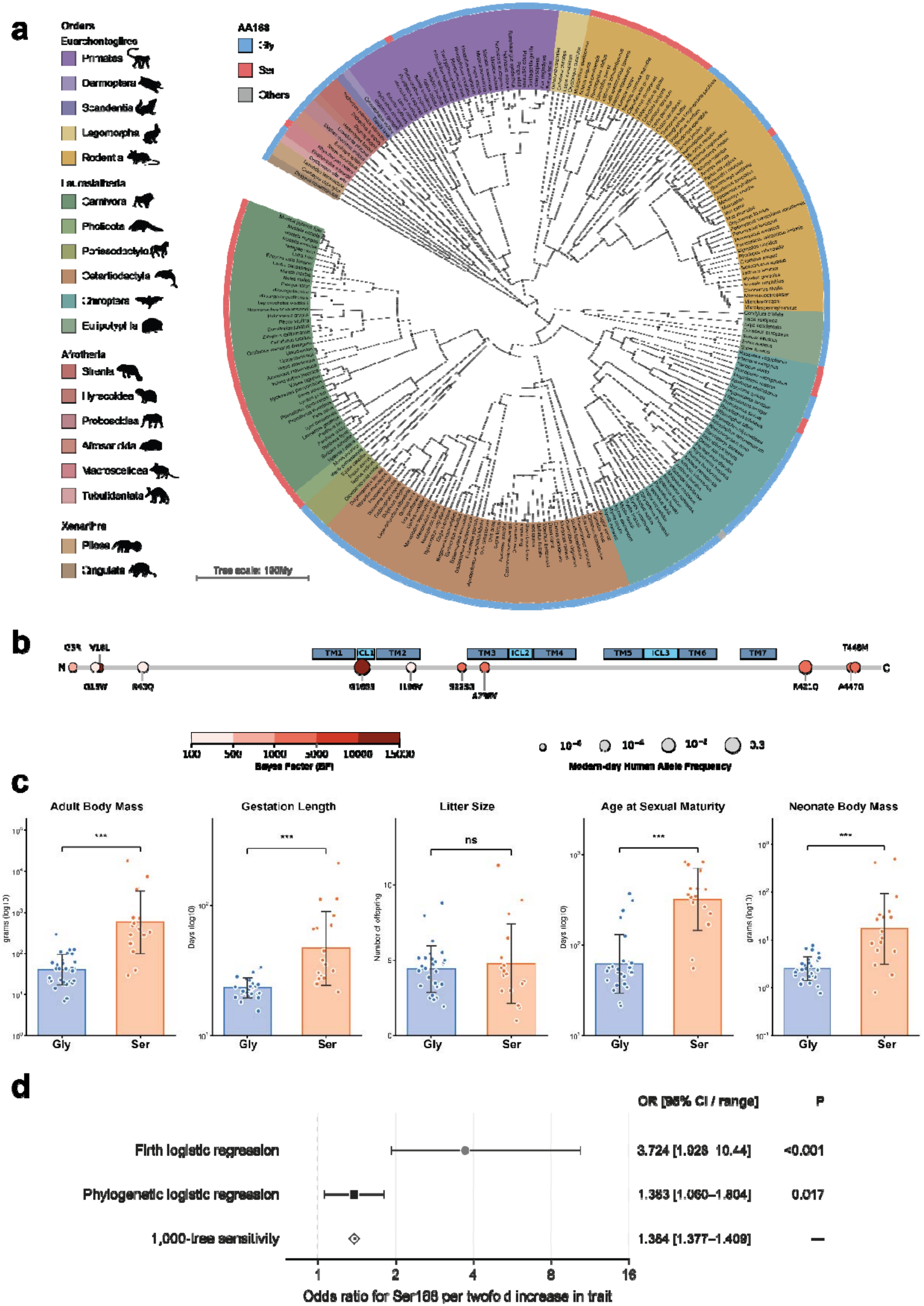
**a:** Distribution of amino acid states at position 168 across the mammalian GLP1R phylogeny. The phylogenetic tree includes 236 placental mammal GLP1R sequences and is rooted according to the TimeTree species phylogeny. Taxonomic orders are indicated by the coloured outer ring. The amino acid present at human position 168 is shown in the outermost ring, with glycine (G) in blue, serine (S) in red, and all other amino acids in grey. **b:** FADE plot. FADE analysis best hits mapped on the human GLP1R protein sequence. Bubble colour represents the Bayes factor inferred by FADE. Bubble size is proportional to the logarithm of the allele frequency observed in modern-day human population. Transmembrane helices and intracellular loops are shown above the receptor sequence. **c:** Adult body mass, gestation length, sexual maturity age and neonate body mass in Rodentia carrying Glycine or Serine in GLP1R corresponding to human position 168. Statistical comparisons were performed using the Mann–Whitney U test (***, *P* < 0.001; ns, not significant). These comparisons were not adjusted for phylogenetic relatedness. **d,** Association between adult body mass and the presence of Ser168 in rodents (n = 48 species). Filled symbols represent odds ratios and 95% confidence intervals estimated using Firth and phylogenetic logistic regression. The open diamond represents the median odds ratio and the minimum–maximum range obtained from converged models across 1,000 phylogenetic trees. Body mass was log10-transformed, with odds ratios expressed per twofold increase in adult body mass.

Directional selection analysis using FADE identified residue corresponding to position 168 of the human GLP-1R as the second highest-ranked site, with strong evidence supporting directional amino-acid evolution towards serine (Bayes factor = 13,812.2; **Figure. 5b**). Thus, the amino-acid state encoded by the derived human rs6923761-A allele corresponds to a residue favoured during the evolutionary diversification of mammalian GLP-1R.

To investigate potential phenotypic correlates of this amino-acid variation, we focused on Rodentia, an order in which both glycine and serine states were represented. Species carrying Ser168 exhibited greater adult and neonatal body mass, longer gestation and later sexual maturation than species carrying Gly168, whereas litter size did not differ between the two groups (**Figure. 5c**).

Exploratory comparisons of dietary composition within Rodentia revealed nominal differences between amino-acid groups, with Ser168-carrying species exhibiting a greater median contribution of plant material to their diet (**Supplementary Table 3**). Although these comparisons do not account for phylogenetic relatedness, they indicate that the occurrence of Ser168 across mammals is not restricted to species consuming predominantly animal-based diets.

After accounting for phylogenetic relatedness, the association with adult body mass remained significant (OR = 1.38 per twofold increase in body mass, 95% CI 1.06–1.80; P = 0.017; **Figure. 5d**), whereas associations with gestation length (P = 0.056) and age at sexual maturity (P = 0.999) were no longer statistically significant. Sensitivity analyses across 1,000 alternative phylogenetic trees supported the robustness of the adult body mass association (median OR = 1.384, range 1.377–1.409), whereas estimates for age at sexual maturity exhibited substantially greater variability **(Supplementary Fig. 6**).

Collectively, these observations identify residue 168 as a site of directional amino-acid evolution across mammalian GLP-1R and associate the serine state with greater adult body mass in rodents, independently of phylogenetic relatedness. The correspondence between the amino-acid state favoured during mammalian evolution and that associated with recent human adaptation raises the possibility that variation at this receptor position is relevant to the evolutionary regulation of growth and energy allocation.

### Functional characterisation of the Paleolithic GLP-1R haplotype

The evolutionary history of Ser168 prompted us to investigate the functional properties of the human haplotype on which this substitution arose. Analysis of the GLP1R locus revealed that the derived rs6923761-A allele occurs in linkage disequilibrium with rs1042044-C, encoding a leucine-to-phenylalanine substitution at position 260 (L260F) and absent from Figure 2 due to its multi-allelic status in human populations. These variants define three major coding haplotypes, hereafter referred to as Ancestral (G168/L260), Reference (G168/F260) and Paleolithic (S168/F260).

To investigate whether these naturally occurring haplotypes were associated with differences in receptor expression, we analysed GLP1R transcript abundance in 506 human pancreatic islet samples. Islets from individuals homozygous for the Paleolithic haplotype exhibited lower GLP1R transcript abundance than those from Ancestral homozygotes (**Figure. 6a**), identifying an association between evolutionary variation at the GLP1R locus and its expression in a physiologically relevant endocrine tissue. Whether this association reflects the coding substitutions themselves or additional linked regulatory variation remains to be established.

**Figure. 6.**
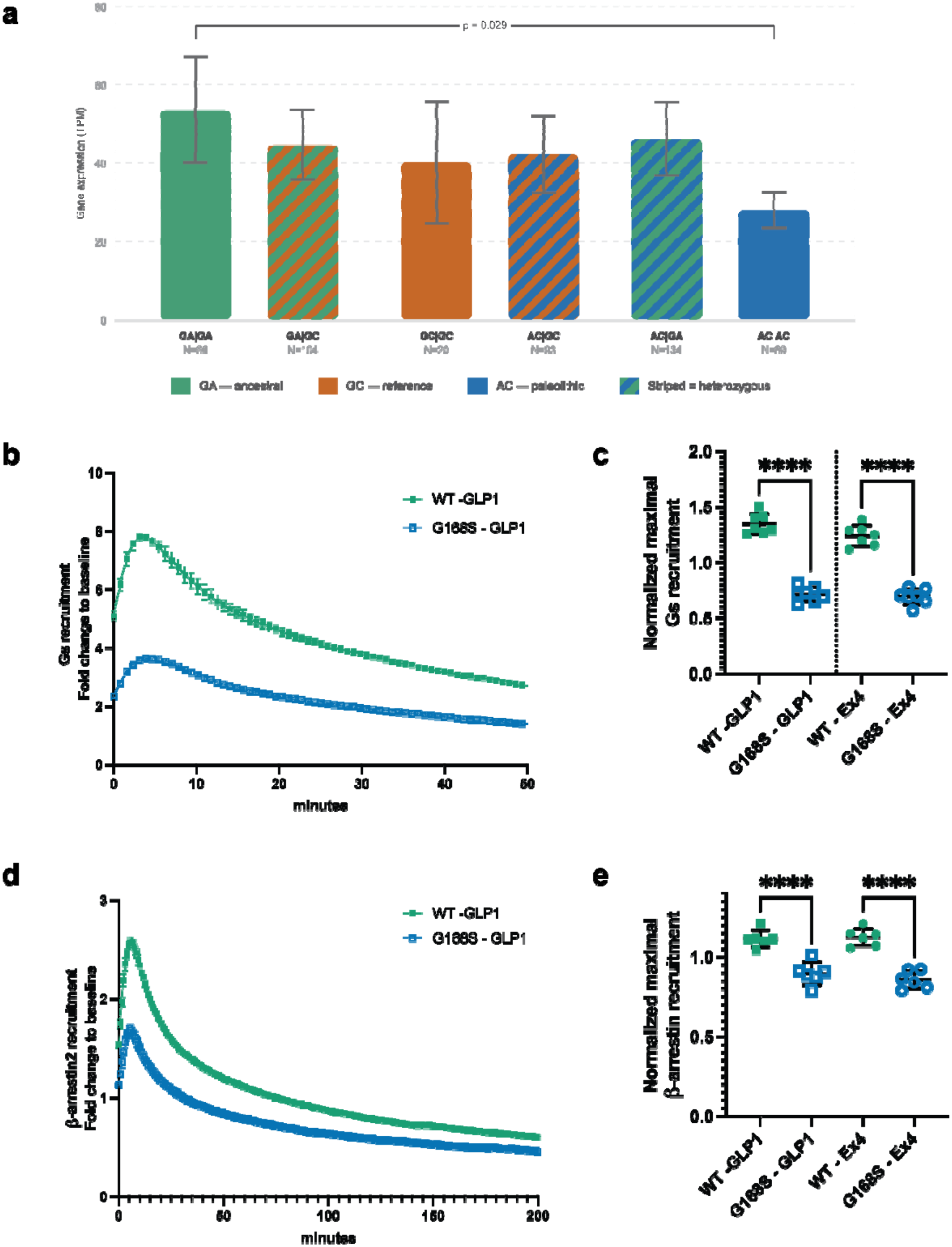
Functional consequences of naturally occurring variation in GLP-1R. **a,** GLP1R transcript abundance in human pancreatic islets across six diplotypes, expressed as transcripts per million (TPM). Ancestral (GA), Reference (GC) and Paleolithic (AC) haplotypes are indicated in green, orange and blue, respectively. Solid bars represent homozygous diplotypes, whereas striped bars represent heterozygous diplotypes. Sample sizes are indicated below each bar. The comparison between Ancestral and Paleolithic homozygotes, adjusted for covariates, is indicated (P = 0.029). **b,** Representative time course of Gs recruitment following 100nM GLP-1 stimulation of the ancestral GLP-1R (WT; G168/L260) and the engineered G168S receptor (S168/L260), expressed as fold change relative to the pre-stimulation baseline. **c,** Quantification of normalised maximal Gs recruitment following stimulation with 100nM of GLP-1 or exendin-4 (Ex4) (n=7). **d,** Representative time course of β-arrestin 2 recruitment following 100nM GLP-1 stimulation of the ancestral and G168S receptors. **e,** Quantification of normalised maximal β-arrestin 2 recruitment following stimulation with 100nM GLP-1 or 100nM Ex4 (n=6). Filled green symbols represent the ancestral receptor, and open blue symbols represent the G168S receptor on the ancestral sequence background. Squares and circles indicate stimulation with GLP-1 and Ex4, respectively. Data are presented as mean ± s.d. Statistical comparisons in a were performed using linear regression restricted to homozygous diplotypes, with Paleolithic homozygotes (AC|AC) as the reference group. Secondary analyses included adjustment for sex and study. Statistical comparisons in c and e were performed using ANOVA followed by correction for Tukey’s multiple-comparisons (****, adjusted P<0.0001).

Given the localisation of residue 168 within the first intracellular loop of human GLP-1R, we next investigated whether G168S influenced receptor interactions with intracellular signalling partners.

To investigate the functional consequences of the positively selected G168S substitution, we initially introduced this amino-acid change into the ancestral GLP-1R sequence. G168S reduced Gs recruitment following stimulation with native GLP-1 and exendin-4 (**Figure. 6b-c**), accompanied by attenuated β-arrestin recruitment, particularly following exendin-4 stimulation (**Figure. 6d-e**).

We subsequently investigated the consequences of G168S on the L260F background, corresponding to the receptor sequence context in which the Paleolithic haplotype emerged. Whereas GLP-1-induced receptor internalisation and recruitment to early endosomes were broadly preserved, tirzepatide elicited a greater maximal internalisation response at the Paleolithic receptor following agonist washout (**Supplementary Figure 7**).

These observations suggest that the functional consequences of G168S may not be adequately described as a uniform gain or loss of receptor activity. Instead, the G168S substitution appears to influence distinct aspects of receptor signaling and intracellular trafficking, with downstream consequences potentially dependent on the activating ligand and on cellular context. Together with the haplotype-associated differences in GLP1R transcript abundance, these findings identify potential molecular contributors to the physiological variability associated with naturally occurring GLP1R haplotypes.

### GLP1R haplotypes and human postprandial physiology

To explore the physiological relevance of evolutionary variation at the GLP1R locus, we analysed oral glucose tolerance test and isoglycaemic clamp data from a recruit-by-genotype cohort of 37 individuals carrying different combinations of the Ancestral, Reference and Paleolithic haplotypes **(Table 1)**.

**Table 1.** Participant demographics by phased diplotype.

| **Characteristic** | **Overall**<br>(n = 37) | **A_C//A_C**<br>(Paleolithic)<br>(n = 3) | **G_A//A_C**<br>(n = 11) | **G_A//G_A**<br>(Ancestral)<br>(n = 7) | **G_C//G_A**<br>(n = 8) | **G_C//A_C**<br>(n = 6) | **G_C//G_C**<br>(Reference)<br>(n = 2) |
|---|---|---|---|---|---|---|---|
| Age (years) | 50.8 ± 5.9 | 54.8 ± 5.4 | 48.1 ± 4.5 | 47.7 ± 5.7 | 54.4 ± 4.0 | 51.0 ± 7.5 | 55.7 ± 6.6 |
| Sex, female | 12 (32.4%) | 0 (0.0%) | 1 (9.1%) | 3 (42.9%) | 5 (62.5%) | 3 (50.0%) | 0 (0.0%) |
| Sex, male | 25 (67.6%) | 3 (100.0%) | 10 (90.9%) | 4 (57.1%) | 3 (37.5%) | 3 (50.0%) | 2 (100.0%) |
| Height (cm) | 174.1 ± 8.8 | 166.0 ± 3.6 | 179.3 ± 9.5 | 172.9 ± 7.7 | 171.8 ± 5.8 | 170.1 ± 7.5 | 183.8 ± 11.7 |
| Weight (kg) | 75.4 ± 14.4 | 70.0 ± 11.4 | 83.0 ± 14.0 | 76.5 ± 16.2 | 66.4 ± 13.1 | 71.5 ± 12.6 | 84.8 ± 4.2 |
| Body mass index (kg/m<sup>2</sup>) | 24.7 ± 3.2 | 25.4 ± 3.9 | 25.6 ± 2.8 | 25.4 ± 3.4 | 22.4 ± 3.5 | 24.6 ± 2.6 | 25.2 ± 2.0 |
| Waist circumference (cm) | 85.9 ± 12.2 | 82.7 ± 11.5 | 92.8 ± 10.3 | 85.9 ± 12.9 | 77.2 ± 11.5 | 83.7 ± 12.0 | 95.0 ± 5.7 |
| Hip circumference (cm) | 99.7 ± 9.2 | 96.3 ± 4.5 | 100.9 ± 9.8 | 103.4 ± 8.2 | 95.0 ± 12.9 | 100.2 ± 5.0 | 103.5 ± 3.5 |
| Waist-to-hip ratio | 0.86 ± 0.10<sup>a</sup> | 0.86 ± 0.08 | 0.92 ± 0.08 | 0.83 ± 0.10 | 0.82 ± 0.11 | 0.80 ± 0.09<sup>a</sup> | 0.92 ± 0.02 |

Values are mean ± standard deviation. Column headings show the number of participants in each group.
<sup>a</sup> Waist-to-hip ratio was available for 36 participants overall and 5 of 6 participants in the G\_C//A\_C group.

Following oral glucose administration, changes in circulating glucose concentrations from fasting differed nominally across the six diplotypes (P = 0.046). Paleolithic homozygotes exhibited a pronounced early glucose excursion followed by a return towards fasting concentrations at 120 minutes, whereas Reference homozygotes displayed a more delayed glucose response (**Figure. 7a**).

**Figure. 7.**
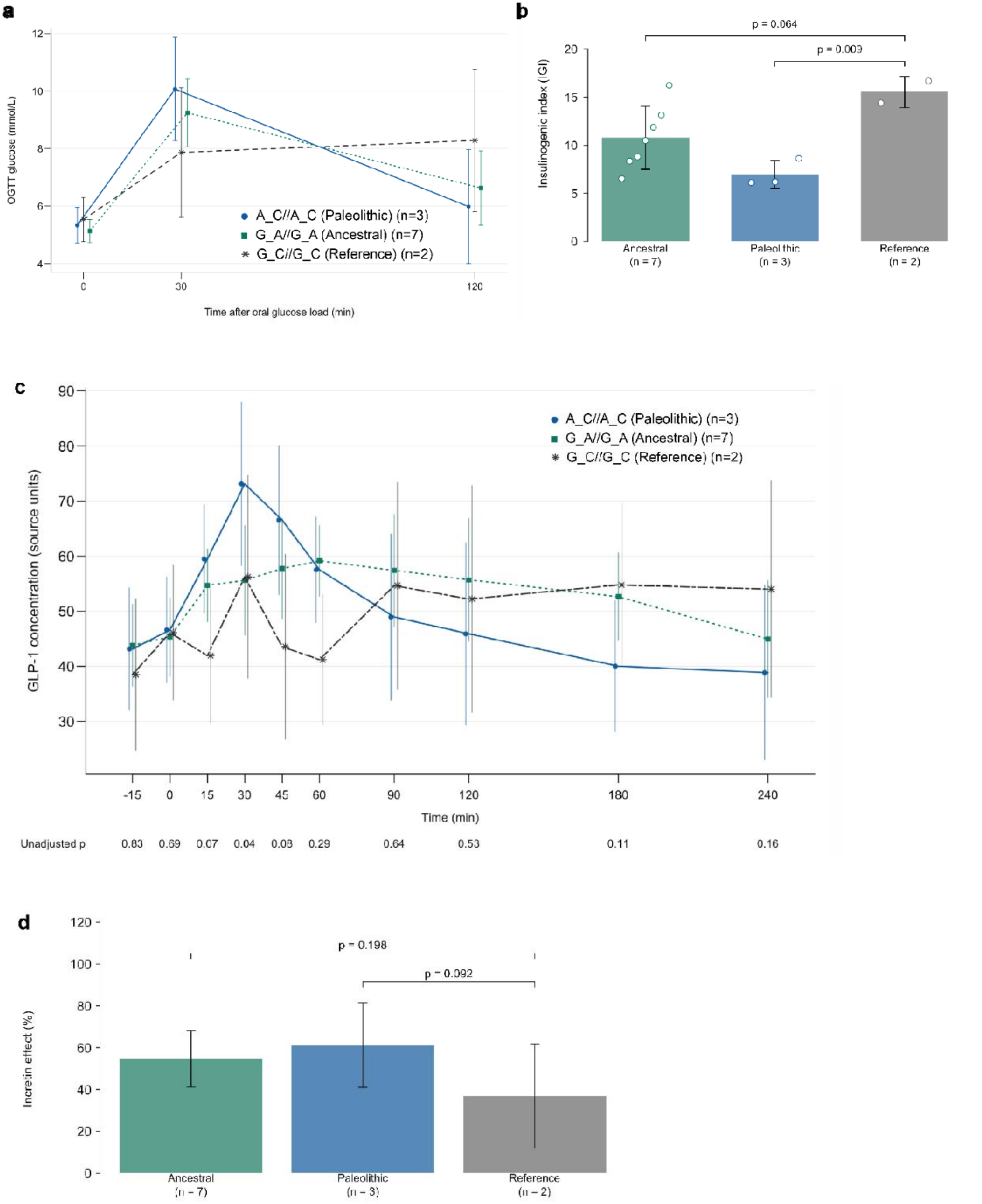
Association of GLP1R diplotypes with human glucose homeostasis and incretin physiology. Metabolic responses were examined in 37 participants undergoing an oral glucose tolerance test (OGTT) and an isoglycaemic intravenous glucose infusion. The three homozygous diplotypes are displayed: Paleolithic (AC/AC, n = 3), Ancestral (GA/GA, n = 7) and Reference (GC/GC, n = 2). **a,** Circulating glucose concentrations at 0, 30 and 120 min following administration of 75 g oral glucose. Points and error bars represent estimated means and pointwise 95% confidence intervals (CIs) from a model including all six diplotypes, adjusted for age, body mass index (BMI), sex and PAM S539W genotype. **b,** Insulinogenic index (IGI) across homozygous diplotypes. Bars represent means ± s.d., with individual participants shown as dots. P values indicate two-sided, unadjusted pairwise contrasts against the Reference group from a one-way analysis of variance (ANOVA). **c,** Temporal profiles of circulating GLP-1 concentrations during the OGTT. Curves represent estimated means and pointwise 95% CIs adjusted for age, BMI, sex and PAM S539W genotype within the three homozygous groups. P values below the x-axis indicate unadjusted omnibus tests across the three homozygous diplotypes at each sampling time. Unadjusted repeated-measures ANOVA restricted to participants with complete profiles yielded overall diplotype P values of 0.750 for Paleolithic versus Reference and 0.701 for Ancestral versus Reference, with corresponding diplotype-by-time interaction P values of 0.074 and 0.109, respectively. Interaction P values were corrected using the Greenhouse–Geisser method. One Ancestral participant was excluded from the repeated-measures analysis owing to an incomplete GLP-1 profile. **d,** Glucose utilisation-derived incretin effect across homozygous GLP1R diplotypes. Models were adjusted for age, BMI, sex and PAM S539W genotype. Bars represent adjusted means with 95% confidence intervals. Brackets indicate two-sided pairwise comparisons of each diplotype with the Reference group. P values were not corrected for multiple testing.

Although overall insulin profiles did not differ significantly across diplotypes (P = 0.317) (**Supplemental Figure 8**), Paleolithic homozygotes exhibited a lower insulinogenic index than Reference homozygotes in unadjusted analyses (P = 0.009; **Figure. 7b**), consistent in direction with previously reported associations between the Paleolithic haplotype and reduced early insulin secretion in a large paediatric cohort with obesity^20^. This association was not supported by a significant haplotype dosage effect across the entire cohort.

Circulating total GLP-1 appeared to rise earlier in Paleolithic than in Reference homozygotes **(Figure 7c)**. Among the 11 participants with complete profiles, the diplotype-by-time interaction across all three groups was nominally significant (Greenhouse–Geisser P = 0.0026). The pairwise interaction tests gave P = 0.074 for Paleolithic versus Reference and P = 0.109 for Ancestral versus Reference. The glucose utilisation-derived incretin effect was numerically greater in Paleolithic and Ancestral homozygotes than in Reference homozygotes (58.8%, 56.0% and 35.3%, respectively), but these differences were not statistically significant following covariate adjustment (**Figure. 7d).**

Together, these exploratory observations motivate further investigation of whether evolutionary variation at the GLP1R locus influences the temporal coordination of nutrient-dependent endocrine and metabolic responses. However, the limited sample size and the absence of multiple-testing correction preclude definitive attribution of these physiological differences to the Paleolithic haplotype or to G168S specifically.

## DISCUSSION

The emergence of GLP-1R agonists as transformative therapies for obesity and type 2 diabetes has highlighted the physiological and clinical significance of naturally occurring variation in GLP1R. Here, we identify an evolutionary dimension to this variation by reconstructing the history of a pharmacogenetically relevant missense variant, G168S, in human populations and examining its evolutionary significance across mammals. Our findings reveal an unexpected correspondence between the amino-acid state favoured during mammalian GLP-1R evolution and that which increased in frequency during the Upper Paleolithic in ancestral West Eurasian populations.

Ancient genomic data and forward-time simulations suggest that the derived rs6923761-A allele emerged as a de novo mutation after the Out of Africa, at around 45kya in the ancestors of present-day West Eurasians on a relatively rare haplotype and experienced a short episode of positive selection, followed by a relaxation of selective pressure. In fact, genetic drift alone, in light of the inferred demographic changes, is sufficient to explain the frequency distribution of the mutation in present-day populations after the initial selective event, indicating that radical shifts in food production introduced by the advent of farming and animal husbandry in the Neolithic period are unlikely to have exerted further pressures on the allele. A very recent reiteration of selective pressure in the genome of West Eurasians may be advocated when looking at the SDS results, which would be tempting to associate with recent changes in European lifestyle after the last Industrial Revolution. The inferred timing of the initial selective event predates the emergence of agriculture and coincides with a period of pronounced environmental variability. Given the role of GLP-1R in coordinating nutrient availability with endocrine and behavioural responses, fluctuations in nutritional resources represent a plausible environmental context for selection at this locus. Nevertheless, the precise selective agent and the physiological phenotype underlying the inferred adaptive event remain unknown.

The evolutionary significance of GLP-1R residue 168 extends beyond the recent history of human populations. Comparative analysis of 236 placental mammals identified the position homologous to residue 168 in the human GLP-1R sequence as one of the strongest signals of directional amino-acid evolution in the receptor, favouring the same serine state encoded by the derived human allele. The occurrence of serine at this position across mammalian lineages with diverse ecological and nutritional strategies suggests that its evolutionary significance may not be restricted to a particular dietary niche.

The presence of Ser168 in all sampled representatives of Carnivora and Pholidota raises questions about the relationship between GLP-1R evolution and nutritional ecology. Obligate carnivores, such as felids, exhibit distinctive features of glucose metabolism, including relatively low insulin sensitivity and attenuated glucose-stimulated insulin secretion, which have been proposed to facilitate metabolic homeostasis under conditions of restricted carbohydrate availability and intermittent feeding^21^. However, within Rodentia, Ser168-carrying species exhibited a greater median contribution of plant material to their diet than Gly168-carrying species. Although these dietary comparisons do not account for phylogenetic relatedness, the occurrence of Ser168 across species with markedly different dietary strategies argues against a simple interpretation of this amino-acid state as an adaptation to carnivory. Together with the shared ancestry of Carnivora and Pholidota, these observations warrant caution in attributing the distribution of Ser168 to a specific dietary selective pressure. Instead, variation at this position may relate to broader aspects of nutrient-dependent metabolic regulation and energy allocation across mammals.

Rodent species carrying Ser168 exhibited greater body mass, longer gestation and delayed reproductive maturation in unadjusted analyses. However, only the association with adult body mass remained statistically significant after accounting for phylogenetic relatedness and was robust to phylogenetic uncertainty across 1,000 alternative trees. Although the substantial allometric relationships between these traits preclude their interpretation as independent phenotypic consequences of Ser168, the association with adult body mass motivates investigation of whether evolutionary variation in incretin signalling contributes to the regulation of growth and energy allocation across mammalian species. The previously reported association between rs6923761 and standing height in humans^22^ provides an additional, albeit indirect, connection to growth-related phenotypes.

Our functional characterisation of G168S and the human Paleolithic haplotype identifies potential molecular correlates of this evolutionary variation. The association between the Paleolithic haplotype and lower GLP1R transcript abundance in human pancreatic islets relative to the ancestral haplotype suggests that naturally occurring genetic variation at this locus may influence receptor expression in an endocrine context. Introduction of G168S into the ancestral receptor reduced Gs recruitment following stimulation with native GLP-1 and exendin-4, accompanied by attenuated β-arrestin 2 recruitment. On the L260F background, corresponding to the receptor sequence context in which the Paleolithic haplotype emerged, GLP-1-induced receptor internalisation and recruitment to Rab5-positive early endosomes were broadly preserved. By contrast, tirzepatide elicited a greater maximal internalisation response at the Paleolithic receptor following agonist washout, accompanied by numerically greater recruitment to early endosomes. These observations suggest that G168S influences distinct aspects of receptor signalling and intracellular trafficking, with functional consequences potentially dependent on the activating ligand.

Whether the differences observed in receptor function contribute to the divergent clinical phenotypes previously associated with rs6923761, including reduced glycaemic responsiveness and greater weight loss following GLP-1RA treatment, remains to be established. Our exploratory human physiological analyses suggest potential differences in early insulin secretion and the temporal organisation of postprandial responses. Notably, the same A–C haplotype has previously been associated with reduced early insulin secretion and greater estimated insulin sensitivity in children and adolescents with obesity, raising the possibility that variation in GLP-1R function influences the relationship between insulin secretion and insulin requirements^20^. Although our findings are consistent with the direction of the reported association with early insulin secretion, they do not establish whether the Paleolithic haplotype influences insulin sensitivity. Whether the functional consequences of G168S depend on the amino-acid state at residue 260 remains to be established through systematic comparison of all four receptor configurations under matched experimental conditions. This is also an important consideration when comparing human haplotypes with mammalian orthologues.

Together, the human and comparative evolutionary findings motivate a model in which diversification of GLP-1R contributes to variation in the physiological coordination of nutrient availability, metabolic responses and longer-term energy allocation. The absence of detectable associations with specific dietary preferences or food-related behaviours in the UK Biobank is compatible with, although not evidence for, a selective advantage mediated by the physiological handling of available nutrients rather than adaptation to a particular dietary composition. Under conditions of intermittent food availability, variation in incretin signalling may have influenced the balance between immediate metabolic requirements and longer-term energy allocation, including investment in growth. Importantly, the phenotypic consequences of genetic variants selected under conditions of fluctuating nutrient availability may be attenuated or difficult to detect in contemporary populations characterised by sustained nutrient abundance. This may partly explain the absence of detectable associations with specific dietary preferences or food-related behaviours in the UK Biobank, as well as the lack of evidence for sustained positive selection following the initial Paleolithic selective event. Although our findings do not establish that the same physiological mechanism underlies selection at residue 168 across mammals and humans, they identify a shared molecular position through which these evolutionary processes can be investigated.

More broadly, our study illustrates how the evolutionary history of a therapeutic target can provide biological context for contemporary pharmacogenetic variation. Whereas naturally occurring variation in GLP-1R evolved in the context of endogenous hormonal regulation, contemporary incretin-based therapies expose these receptor variants to agonists with distinct pharmacological properties and prolonged durations of action. The identification of a correspondence between mammalian directional evolution, recent human adaptation and present-day variation at GLP1R highlights the potential of evolutionary biology to inform our understanding of interindividual differences in metabolic physiology and therapeutic responsiveness.

## Acknowledgements

UK Biobank data was accessed through Projects number 86275 and 82779. We thank Jens Juul Holst and colleagues for performing GLP-1 measurements in the Oxford Biobank cohort.

## Ethics approval and consent to participate

Human pancreatic islet genotype and transcriptomic data were obtained from previously published studies^23–25^ which were deposited in the European Genome-phenome Archive under the following accession numbers EGAS00001005535; EGAS00001003997; EGAD00001009102. Ethical approvals and informed consent procedures for the original collection and use of human pancreatic tissue are described in the respective publications. Secondary analyses were conducted in accordance with the applicable data access agreements. No additional human tissue collection or participant recruitment was undertaken for this component of the study.

Human metabolic and physiological data analysed in the present study were obtained from participants enrolled in a previously reported prospective observational study^26^. All participants provided written informed consent. The secondary analyses presented here were conducted within the scope of the original ethical approval and participant consent. The original study protocol was approved by the Oxford B NRES Research Ethics Committee (15/SC/0072) and registered at ClinicalTrials.gov (NCT02723110). All procedures were conducted in accordance with the principles of the Declaration of Helsinki.

## Material and Methods

### Genetic dataset

Allele frequency analyses selection scans were performed on the Allen Dataset, v66.2M^27^, containing 23625 samples and 2142271 SNPs.

### PBS through time

We analyzed the signal of selection on rs6923761 implemented in the PBS statistics described in Yi et al^10^.

The populations were labelled according to their origin and binned at different time points as described in **Supplementary Table 2.** In all the analyses, the outgroup was the African Sub Saharan (YRI) and the control was the East Asian (CHB), a total of 2142261 SNPs were analyzed and we collected the percentile of rs6923761 for each triplets at each time bin.

The PBS formula used is the following:

For each pair of populations X and Y, we transformed the pairwise estimate into a genetic distance.

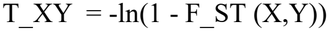

We then calculated the branch length for population A.

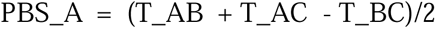

Where A is the target population B are the East Asian and C is the SubSaharan outgroup.

This value was computed for all the SNPs of our dataset and to each SNP we assigned a percentile

### Haplostrip

To produce the plot of the haplotypes in the regions containing the rs6923761 locus, the Haplostrips software14 was used on phased biallelic SNPs from the 1000 Genome Project Phase 328. This software displays each non-monomorphic locus within a predefined region as a column, and each row represents a phased haplotype. Each haplotype is labeled with a color that corresponds to its carrier’s chosen label: 10 Yoruban samples were chosen as Africans (yellow), 10 Han Chinese as East Asians (red) and 10 British as West Eurasians (blue), for a total of 60 haploid samples. We analyzed their haplotypes in a 10kb region containing the rs6923761 locus among 92 others (option -i chr6:39033897-39048804). The haplotypes were ordered with Haplostrips’ default sorting method (-S 1), clustering and sorting based on distance from a reference haplotype, which we set as one of the blue haplotypes (-r HG00099_2).

### MSMC and HapROH Ne

Estimates of West Eurasian Palaeolithic effective population size (Ne) were obtained from both present-day and ancient samples, respectively using either MSMC2^17^ or HapROH^16^. In the first case, we inferred changes in Ne from 4 present-day British (GBR) and Tuscan (TSI) samples from the 1000 Genomes Project (Phase 3), as well as 4 present-day French individuals from the HGDP (SMXX). In converting output coalescent rates into Ne, we assumed a generation time of 29 years and a mutation rate of 1.25e-8 (SMXX). As for HapROH, we used it to infer runs of homozygosity in all ancient Eurasian individuals of the AADR (v66.p1) dated between 20-50 Ky BP and with >400,000 SNPs covered on the 1240K SNP set. From the sum of ROH segments between 4 and 20cM, we then infer Ne with the maximum-likelihood framework implemented in HapROH (SMXX).

### Simulations

We simulated a wide array of selection scenarios using simuPOP^15^, we simulated a set of populations with changing demography or fixed Ne (1000 and 3000) for different time periods, and we collected the allele frequency trajectory of a marker that starts with 5 carriers of the allele at time 0. Different selection coefficients, including neutrality (s00) were applied to the specific derived allele (so from 0.001 to 0,05); selection started at time 0 and continued for 9 Kya or 30 Kya.

The simulated population is characterized by random mating and an equal sex ratio. Each scenario was replicated 1000 times.

### Paleoclimate reconstruction

Using the R package pastclim, we downloaded palaeoclimatic data from Beyer et al. (2020) and extracted values for all yearly variables ("min_temperature", "max_temperature", "biome", "npp", "lai", “BIO1", "BIO4", "BIO5", "BIO6", "BIO7", "BIO8", "BIO9", "BIO10", "BIO11", "BIO12", "BIO13", “BIO14", "BIO15", "BIO16", "BIO17", "BIO18", "BIO19") over a geographic region roughly covering the population hub where humans having left Africa some 60Kya are believed to have settled before expanding into the rest of Eurasia (Vallini et al. 2024). For every 0.5° cell covered by our hub polygon (43 < Longitude < 65, 29 < Latitude < 40), we thus obtained a palaeoclimatic time series between 46,000-30,000 years BP with a time step of 2,000 years.

### UK Biobank association

The relationship between the consumption of the following type of food ("Oily_fish_intake","Non_oily_fish intake","Processed_meat_intake","Poultry_intake","Beef_intake","Lamb_mutton_intake","Pork_intake"," Cheese_intake","Alcohol_intake_frequency""Breakfast cereal consumed","Bread consumed","Coffee consumed","Alcohol consumed","Bread consumed","Butter margarine on bread crackers","Yogurt ice-cream consumers","Dessert consumers","Sweet snack consumers","Savoury snack consumers","Starchy food consumers","Cheese consumers","Egg consumers","Meat consumers","Fish consumer","Vegetable consumers","Fruit consumers","Vitamin supplement user") and the genotype status a rs6923761 were investigated in the in all UK Biobank participants with relevant phenotypes available, accessing data from Project N 86275 using the following generalied linear model implemented in R correcting for sex and age glm(pheno ∼ geno1 + AGE +SEX+ BMI), we then applied the Bonferroni correction to the results.

### GEVA and SDS data fetching

We collected information on the age of mutation of rs6923761 investigating the GEVA^29^ dataset^30^. Information from recent selection through SDS score^31^ in the North Europeans was obtained from https://datadryad.org/dataset/doi:10.5061/dryad.kd58f.

### FADE analysis

Homologous GLP1R protein sequences were identified by BLASTP^32^ searches against the NCBI non-redundant protein database using the human GLP1R protein sequence as the query (NP_002053.3). For each species, the highest-scoring hit annotated as glucagon-like peptide-1 receptor (GLP1R) was retained. Sequences corresponding to incomplete proteins, anomalously long proteins, or inconsistent annotations were excluded. Species absent from the reference TimeTree phylogeny^33^ were also removed. The alignment was inspected for potential alignment artifacts prior to downstream analyses. The final curated dataset comprised 236 placental mammal GLP1R protein sequences. Multiple sequence alignment was performed using MAFFT v7.490^34^. Maximum-likelihood phylogenies were inferred using IQ-TREE v2.0.7^35^ with the best-fitting substitution model selected by ModelFinder. Directional selection was assessed using the FADE (FUBAR Approach to Directional Evolution) method implemented in HyPhy v2.5.62^36,37^. To evaluate the robustness of the inferred directional selection signal to phylogenetic assumptions, FADE analyses were performed using both the maximum-likelihood gene tree and the TimeTree species topology, with branch lengths re-estimated under the selected substitution model while maintaining the fixed TimeTree topology. The same pattern of directional selection was recovered using both phylogenetic trees, although Bayes factors differed. The TimeTree-based analysis was retained for subsequent analyses because it reflects the accepted species relationships among placental mammals. FADE results were inspected using HyPhy Vision and further processed and visualized using custom Python scripts.

### Comparative analysis of life-history and dietary traits in rodents

Associations between amino-acid variation at the position homologous to human GLP-1R residue 168 and species-level phenotypic traits were investigated within Rodentia, where both glycine (Gly168) and serine (Ser168) states were represented. Life-history traits included adult body mass, gestation length, litter size, age at sexual maturity and neonatal body mass.

Species-level phenotypic and ecological data were compiled from PanTHERIA^38^, EltonTraits^39^, PHYLACINE^40^ and the Animal Diversity Web^41^ (accessed on 01.11.2026). Body mass estimates were preferentially obtained from PanTHERIA, with missing values supplemented using EltonTraits and, subsequently, PHYLACINE. Quantitative dietary composition data were obtained from PHYLACINE, with missing information for two species supplemented using EltonTraits.

Continuous variables were summarised as medians and interquartile ranges and compared between amino-acid groups using Mann–Whitney U-tests.

Associations of adult body mass, gestation length and age at sexual maturity with amino-acid state were further assessed using univariable logistic regression models, with Ser168 specified as the positive outcome. To model proportional rather than absolute differences in phenotypic traits among species, predictors were log10-transformed before analysis. Firth’s bias-reduced penalised logistic regression was implemented using the R package logistf. To account for evolutionary non-independence among species, penalised phylogenetic logistic regression was performed using the phyloglm function of the R package phylolm with the logistic_MPLE method.

For each predictor, analyses were restricted to species with available phenotypic and amino-acid state data, using identical sets of species for the conventional and phylogenetic regression models. Associations were expressed as odds ratios (ORs) per unit increase in the natural logarithm of the predictor, with 95% confidence intervals (CIs) estimated using profile penalised likelihood for Firth’s logistic regression and Wald approximations conditional on the estimated phylogenetic parameter for phylogenetic logistic regression.

Sensitivity to phylogenetic uncertainty was assessed by repeating the phylogenetic regression analyses across 1,000 alternative mammalian phylogenies obtained from PHYLACINE, maintaining the same model specification and species composition for each predictor. ORs from converged models were summarised by their median, minimum and maximum values across trees. These ranges quantify sensitivity to phylogenetic uncertainty and do not represent confidence intervals.

### Genotype-stratified GLP1R expression in human islets

Haplotypes were defined by two coding SNPs, rs6923761 and rs1042044: Paleo (AC), Reference (GC), and Ancestral (GA). Genotype and RNA-seq data were obtained from TIGER^23^, InsPIRE^24^, and Atla et al.^25^, including datasets deposited in the European Genome-phenome Archive (EGA) under accession numbers EGAS00001005535, EGAS00001003997, and EGAS00001006440. Raw genotyping array data underwent quality control checks for missingness, sex concordance, heterozygosity, relatedness, and Hardy–Weinberg equilibrium before imputation using the TOPMed Imputation Server with the r3 reference panel. Raw RNA-seq FASTQ reads were aligned to GRCh38 using Ensembl release 110 gene annotations. Gene-level read counts were generated using featureCounts and normalized to transcripts per million (TPM) to account for sequencing depth and transcript length. For the analysis of GLP1R expression, each of the 506 samples that passed quality control was assigned a diplotype, with haplotype order treated as interchangeable (GA|AC = AC|GA). Associations between diplotype and GLP1R expression were assessed using linear regression restricted to homozygous diplotypes, with AC|AC, the group with the lowest mean expression, serving as the reference group. As a secondary analysis, the model included sex and study as covariates to assess whether the associations persisted after adjustment for these factors.

### GLP-1R intracellular signaling experiments

#### Plasmids

The mini-Gs construct with an N-terminal LgBiT tag (miniGαs, miniGαi, miniGαq, miniGα12) was kindly provided by Prof. Nevin Lambert (Medical College of Georgia). The plasmid encoding β-arrestin-2 with an N-terminal LgBiT tag was purchased from Promega (Madison, WI, USA). The wild-type *GLP1R*-SmBiT expression vector was obtained from Addgene (Watertown, MA, USA). The *GLP1R*-SmBiT G168S mutant was generated on the ancestral GLP1R (L260) via PCR-based site-directed mutagenesis using HiFi DNA assembly and verified by Sanger sequencing. The GloSensor 22F cAMP reporter vector was purchased from Promega.

#### Cell Culture

HEK293T cells were cultured in DMEM, high glucose medium (Euroclone, Milan, Italy) supplemented with 10% fetal bovine serum (Euroclone), 1% L-glutamine (Euroclone), 1% penicillin/streptomycin (Euroclone), and 1% sodium pyruvate (Euroclone).

#### NanoBiT Assays

For mini-Gs recruitment, HEK293T cells were co-transfected with 1 μg of LgBiT-mini-Gs and either wild-type *GLP1R*-SmBiT or the *GLP1R*-SmBiT G168S mutant (0.5 μg per well) in a 12-well plate using Lipofectamine 3000 and P3000 Reagent (Thermo Fisher Scientific), and incubated for 24 h. For β-arrestin-2 recruitment, cells were co-transfected with 0.1 μg of LgBiT-β-arrestin-2 and 0.5 μg of *GLP1R*-SmBiT per well. After 24 h, cells were detached using trypsin (Euroclone), centrifuged (400 × *g*, 5 min), and filtered through a 40-μm cell strainer. Cell viability was assessed using a Countess 3 Automated Cell Counter (Thermo Fisher Scientific) and was typically >90%.

Cells were resuspended in Opti-MEM (Gibco, Grand Island, NY, USA) prewarmed to 37 °C, and 15,000 cells in 100 μL were seeded per well into solid-white 96-well plates (Corning, Corning, NY, USA). Nano-Glo Live Cell Reagent (25 μL; Promega) was added to each well, followed by a 15-min equilibration. Baseline luminescence was recorded for 10 min at 37 °C using a Varioskan microplate reader (Thermo Fisher Scientific). Subsequently, 10 μL of agonist (GLP-1 or exendin-4, prepared by serial dilution in Opti-MEM) was added to achieve a final concentration of 100 nM. Luminescence was recorded in kinetic mode for an additional 2.5 h using standard luminescence settings and normalized to the baseline signal according to the manufacturer’s instructions to determine agonist-induced recruitment.

### Statistical Analysis

For *in vitro* experiments, quantitative data were analyzed using GraphPad Prism 10 (GraphPad Software, San Diego, CA, USA). The reported *n* corresponds to the number of independent biological replicates, and three technical replicates within each experiment were averaged prior to analysis. Data are presented as mean ± SD, with individual biological replicate values shown where possible.

### GLP-1R internalisation and early endosomal recruitment

#### Plasmids

Receptor trafficking was assessed using previously described compartment-specific BRET assays^42^. HEK293T cells were co-transfected with RLuc8-tagged GLP-1R constructs and either Venus–KRAS, a plasma membrane marker, or Venus–Rab5a, an early endosomal marker. Agonist-induced receptor internalisation was quantified as a decrease in BRET between GLP-1R–RLuc8 and Venus–KRAS, whereas recruitment to early endosomes was quantified as an increase in BRET between GLP-1R–RLuc8 and Venus–Rab5a.

Agonist-induced receptor internalisation and recruitment to early endosomes were assessed in HEK293T cells expressing human GLP-1R using bioluminescence resonance energy transfer (BRET)-based assays. Two receptor constructs were compared: the Reference receptor (G168/F260) and the Paleolithic receptor (S168/F260), allowing assessment of the contribution of G168S within the L260F background.

Receptor internalisation was monitored by measuring agonist-induced changes in the BRET signal associated with receptor localisation at the plasma membrane. Recruitment to early endosomes was assessed using a BRET-based assay monitoring the proximity of GLP-1R to the early endosomal marker Rab5.

For kinetic analyses, cells were stimulated with 1 μM GLP-1 or tirzepatide, and ligand-induced changes in BRET were monitored over time. Following 30 min of agonist stimulation, ligands were removed by washout, and BRET measurements continued for approximately 15 min to assess receptor localisation following agonist withdrawal.

Concentration–response relationships were assessed for both agonists and receptor constructs using the area under the curve (AUC) of ligand-induced BRET responses, calculated separately for the pre-washout and post-washout periods. Concentration–response curves were fitted to estimate half-maximal effective concentrations (EC50) and maximal responses (Emax). Maximal responses were expressed relative to the corresponding GLP-1-induced response of the Reference receptor within each experimental condition.

These assays were used to investigate whether the G168S substitution differentially influences agonist-induced receptor internalisation, early endosomal recruitment and receptor localisation following agonist withdrawal.

### Association of GLP1R haplotypes with human glucose and incretin physiology

Metabolic and hormonal data from 37 participants enrolled in a previously described recruit-by-genotype study from the Oxford Biobank were analysed^26^. Participants were originally recruited according to their PAM p.S539W genotype and underwent a 4-h, 75-g oral glucose tolerance test (OGTT) and a matched isoglycaemic intravenous glucose infusion on separate study days. During the isoglycaemic clamp, a variable intravenous infusion of 20% glucose was administered to reproduce the glycaemic profile observed during the OGTT. Details of participant recruitment, experimental procedures and biochemical measurements have been described previously^26^.

For the present study, participants were classified according to their phased GLP1R haplotypes at rs6923761 and rs1042044: Paleolithic (A_C; S168/F260), Ancestral (G_A; G168/L260) and Reference (G_C; G168/F260). The cohort comprised three homozygous diplotype groups (Paleolithic, n = 3; Ancestral, n = 7; Reference, n = 2) and three heterozygous groups (G_A/A_C, n = 11; G_C/G_A, n = 8; G_C/A_C, n = 6). Given the genotype-based recruitment strategy of the original study, PAM p.S539W genotype status was included as a covariate in adjusted analyses.

Glucose and insulin concentrations measured at 0, 30 and 120 min following a 75-g oral glucose load were analysed using multivariate linear models. Overall associations between diplotype and circulating concentrations were assessed using Pillai’s trace, with separate models examining changes from fasting at 30 and 120 min. Models included all six diplotypes and were adjusted for age, body mass index (BMI), sex and PAM S539W genotype status. The insulinogenic index (IGI) was compared across homozygous groups using one-way analysis of variance (ANOVA) and covariate-adjusted linear models. The incretin effect was calculated based on gastrointestinally mediated glucose disposal (GIGD) and was calculated as the difference between the oral glucose load (75 g) and the total glucose dose required during the isoglycaemic intravenous infusion, expressed as a percentage of the oral load.

Circulating total GLP-1 concentrations were analysed at −15, 0, 15, 30, 45, 60, 90, 120, 180 and 240 min using separate linear models at each sampling time. Peak total GLP-1 concentration was defined as the highest available measured concentration, with the earliest sampling time retained in the event of identical maxima. Peak concentration and time to peak were compared using unadjusted and covariate-adjusted linear models. Differences in temporal GLP-1 profiles between Paleolithic or Ancestral homozygotes and Reference homozygotes were assessed using unadjusted repeated-measures ANOVA restricted to participants with complete profiles, applying the Greenhouse–Geisser correction to diplotype-by-time interaction tests.

Haplotype dosage associations were assessed across the full cohort using separate additive linear regression models for each haplotype, coded as zero, one or two copies. Associations with the glucose utilisation-derived incretin effect were additionally evaluated using pairwise contrasts between homozygous groups, with the Reference diplotype as the comparator. Adjusted models included age, BMI, sex and PAM S539W genotype status.

Statistical analyses were performed in R (version 4.6.2). All tests were two-sided where applicable, and confidence intervals were pointwise. Given the exploratory nature of the analyses, P values were not adjusted for multiple testing.

