## Supplemental Tables and Figures for "Paleolithic selection and mammalian evolution at a GLP-1 receptor residue"

\# Equal contribution

* Corresponding author

**Supplementary Information**

**Supplementary Table 1: Mutation Age**

| ***Data [1] source*** | ***Mode*** | ***Mean*** | ***Median*** | ***95% confidence interval*** | ***# pairs*** | ***Quality score*** |
| --- | --- | --- | --- | --- | --- | --- |
| ***Genomes in TGP*** | **1,688.20** | **1,687.40** | **1,686.30** | **1,605.8 – 1,769.7** | **998** | **0.72** |
| ***Genomes in SGDP*** | **1,725.50** | **1,722.70** | **1,721.00** | **1,532.9 – 1,916.8** | **197** | **0.755** |
| ***Combined*** | **1,677.10** | **1,676.30** | **1,675.30** | **1,602.0 – 1,750.2** | **1195** | **0.719** |

**Supplementary Table 2. Sample Description (provided as Excel File)**

**Supplementary Table 3. Summary of Rodent Data**

|  | **N** | **G variant**  **Median [25, 75]perc** | **S variant**  **Median [25, 75]perc** | **p-value*** |
| --- | --- | --- | --- | --- |
| **Adult Body Mass (g)** | 51 | 42.50 [20.73, 67.62] | 438.13 [202.05, 2969.07] | **<0.001** |
| **Gestation Length (days)** | 45 | 23.17 [21.12, 25.88] | 36.61 [27.91, 69.61] | **<0.001** |
| **Litter Size** | 47 | 4.47 [3.32, 5.10] | 4.20 [3.11, 6.16] | 0.974 |
| **Age at Sexual Maturity (days)** | 42 | 51.43 [41.97, 64.38] | 353.48 [253.70, 481.44] | **<0.001** |
| **Neonate Body Mass (g)** | 45 | 2.38 [1.72, 3.75] | 15.17 [6.09, 33.79] | **<0.001** |
| **Diet.Plant** | 51 | 80 [70, 100] | 100 [82.50, 100] | **0.017** |
| **Diet.Vertebrate** | 51 | 0 [0, 0] | 0 [0, 0] | **0.039** |
| **Diet.Invertebrate** | 51 | 20 [0, 20] | 0 [0, 17.50] | **0.047** |

* Mann-Whitney Test

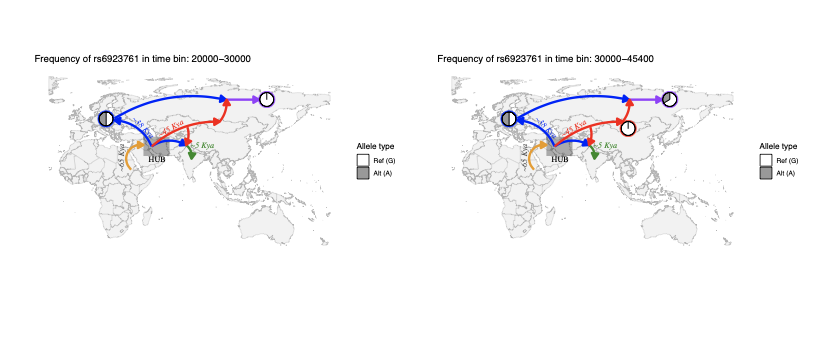

**Supplementary Figure 1 Allele frequency of rs6923761 in worldwide human populations.** The frequency of the rs6923761-A allele (grey) is reported for continental-level populations along with the migration routes that characterized the migration out of Africa. On the left is shown the pattern between 20000 and 30000 ya and on the right the pattern between 30000 and 40000 ya

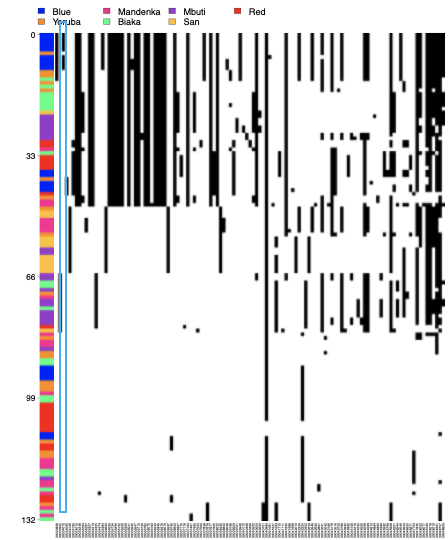

**Supplementary Figure 2. Haplotype context of the rs6923761 locus** (blue column). The chr6:39033897-39048804 region is displayed for diverse African populations which include SAn, Mandenka, Biaka, Mbuti and Yoruba, 20 East Asian (Red) and 20 West Eurasian (Blue) haploid individuals (rows). For each genomic position reported at the bottom of the figure (columns), derived alleles are depicted in black.

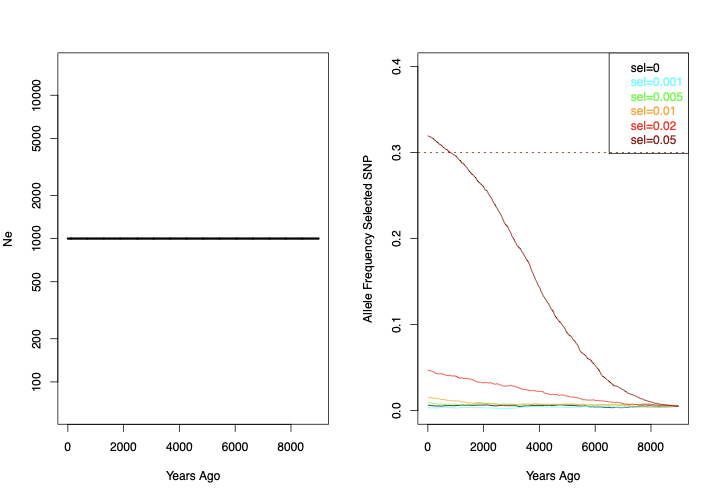

**Supplementary Figure 3. Simulation results in the presence of a small effective population size.** On the left is shown the simulated demography and on the right the allele frequency distribution according to different selection coefficients; we can observe that in the presence of small Ne, a selection coefficient of 0.05 is needed to reach a frequency over 30% in 9 Kya.

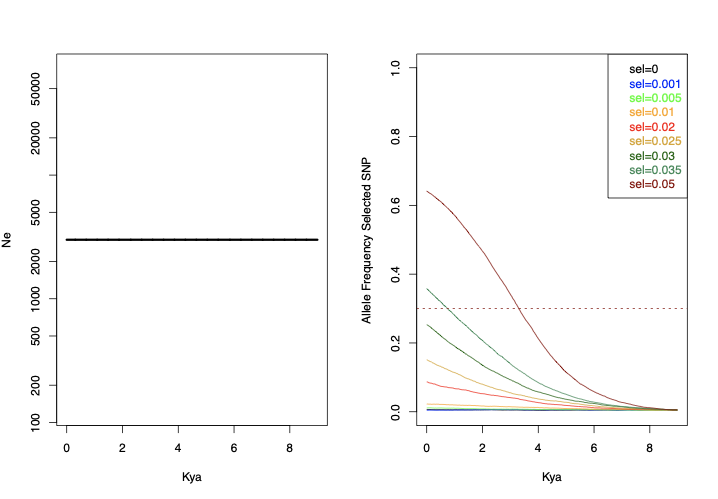

**Supplementary Figure 4. Simulation results in the presence of moderate effective population size (Ne=3000).** On the left is shown the simulated demography and on the right the allele frequency distribution according to different selection coefficients; we can observe that in the presence of small Ne, a selection coefficient of 0.035 is needed to reach a frequency over 30% in 9 Kya.

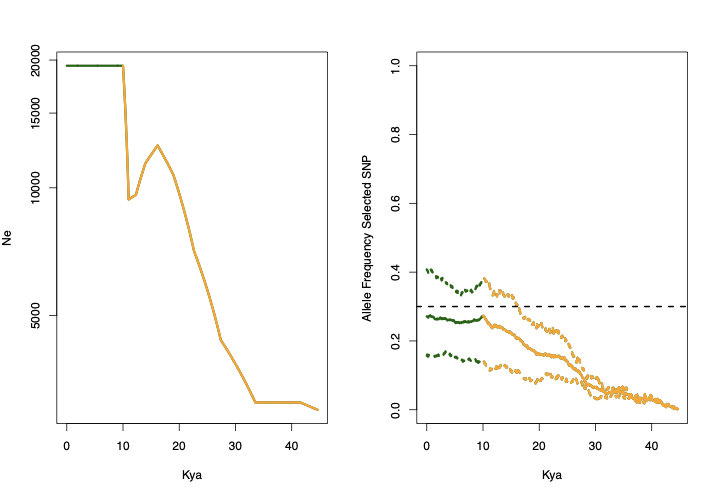

**Supplementary Figure 5. Simulation results in the presence of complete demography inference.** On the left is shown the simulated demography and on the right the allele frequency distribution according to a specific selection coefficient; we can observe that in the presence of small Ne, a selection coefficient of 0.0035 is needed to reach a frequency over 30% in 30 Kya

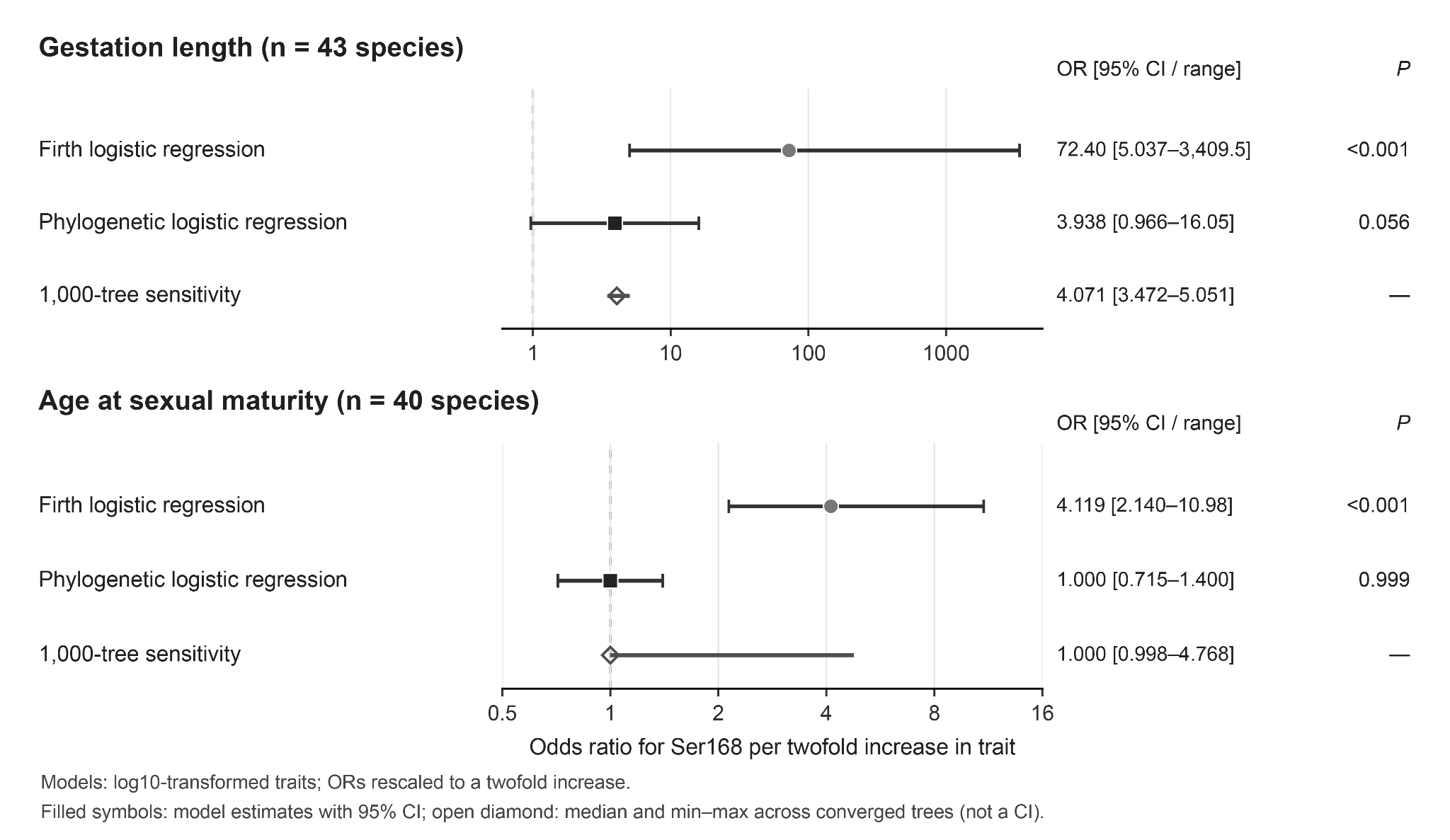

**Supplementary Figure 6. Association between gestation length and GLP-1R Ser168 in rodents.** Filled symbols represent odds ratios (ORs) and 95% confidence intervals estimated using Firth and phylogenetic logistic regression. The open diamond represents the median OR and the minimum–maximum range obtained from converged models across 1,000 alternative phylogenetic trees. Gestation length was log10-transformed, with ORs expressed per twofold increase in gestation length. The dashed vertical line indicates the null association (OR = 1). Ranges across alternative phylogenies quantify sensitivity to phylogenetic uncertainty and do not represent confidence intervals.

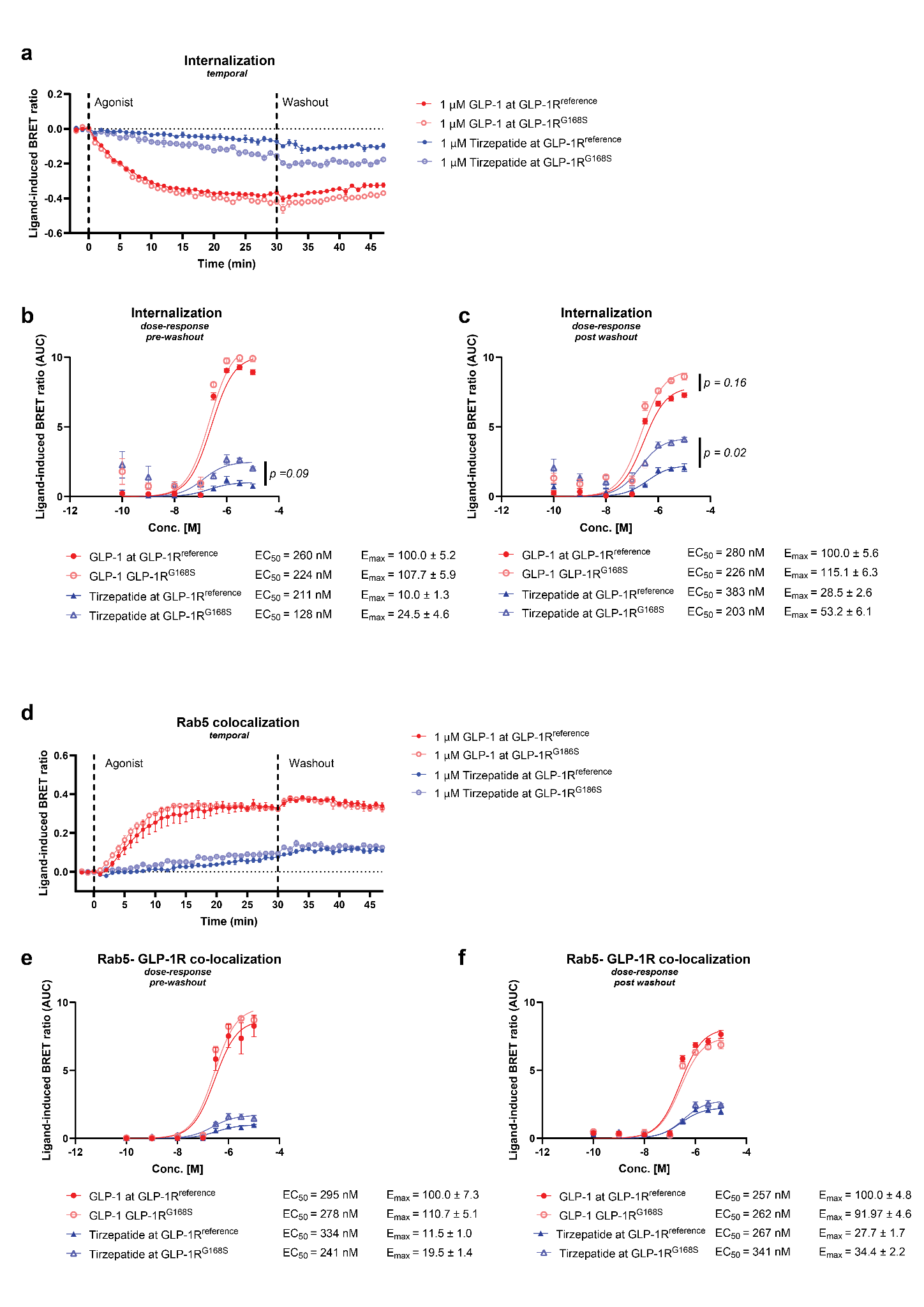
**Supplementary Figure 7.**

**Agonist-induced internalisation and early endosomal recruitment of the Reference and Paleolithic GLP-1 receptors.** Receptor trafficking was assessed using bioluminescence resonance energy transfer (BRET)-based assays in HEK293T cells expressing the Reference (G168/F260) or Paleolithic (S168/F260) GLP-1R constructs. **a,** Time course of receptor internalisation following stimulation with 1 μM GLP-1 or tirzepatide, with agonist washout after 30 min. B,C, Concentration–response curves for GLP-1- and tirzepatide-induced receptor internalisation, calculated from the area under the curve (AUC) of ligand-induced BRET responses before (**b**) and after (**c**) agonist washout.

**d,** Time course of GLP-1R recruitment to Rab5-positive early endosomes following stimulation with 1 μM GLP-1 or tirzepatide and subsequent agonist washout. E,F, Concentration–response curves for GLP-1R–Rab5 colocalisation, calculated from the AUC of ligand-induced BRET responses before (**e**) and after (**f**) agonist washout. Half-maximal effective concentrations (EC₅₀) and maximal responses (Eₘₐₓ) are reported below the corresponding concentration–response curves, with Eₘₐₓ expressed relative to the GLP-1-induced response of the Reference receptor within each experimental condition. Tirzepatide elicited a greater maximal internalisation response at the Paleolithic receptor following agonist washout. GLP-1 and tirzepatide responses are shown in red and blue, respectively, with filled and open symbols representing the Reference and Paleolithic receptors, respectively.

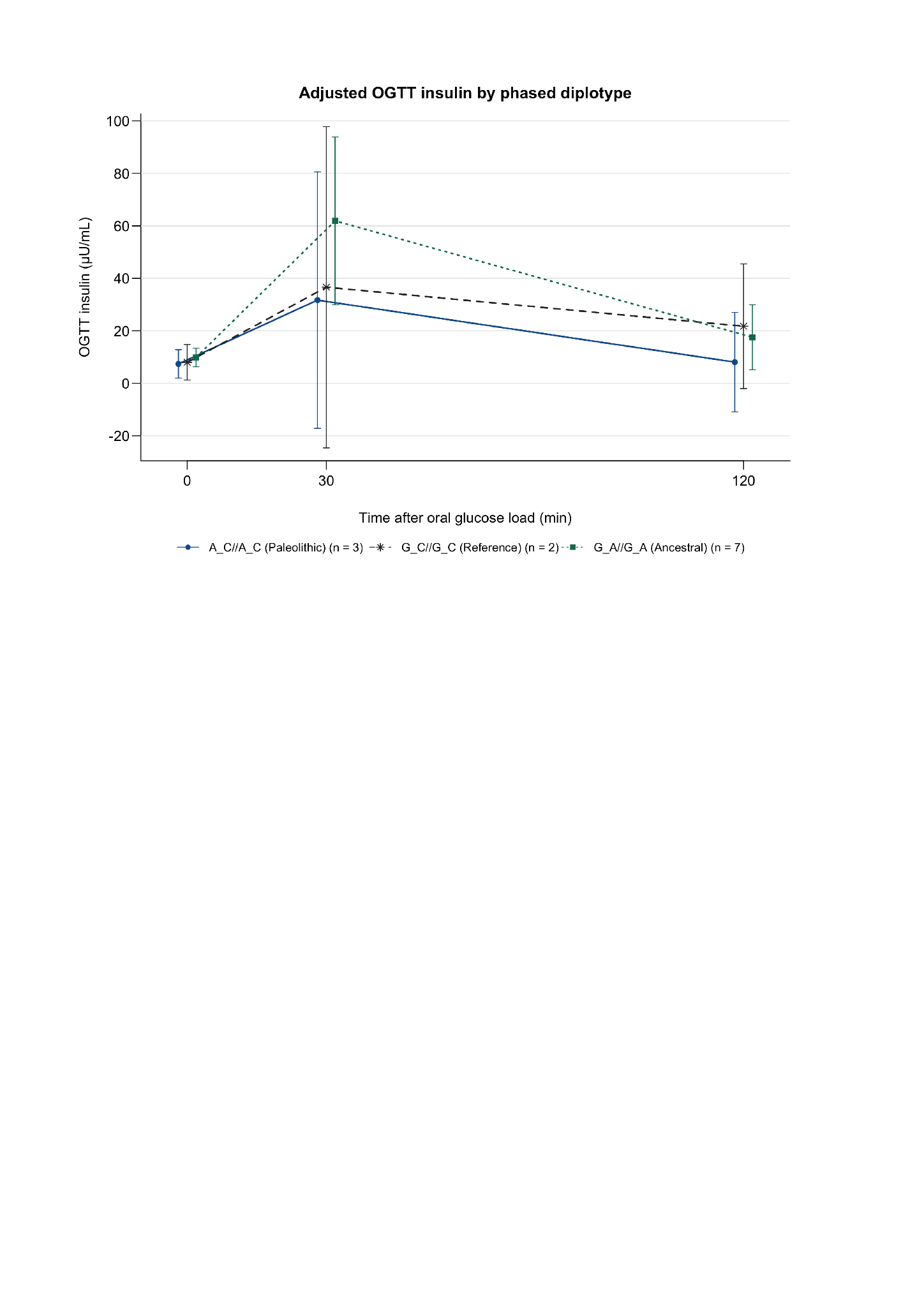
**Supplementary Figure 8.**

**Circulating insulin profiles during an oral glucose tolerance test stratified by GLP1R diplotype.** Insulin concentrations were measured at baseline (0 min), 30 and 120 min following administration of 75 g oral glucose. The three homozygous diplotypes are displayed: Paleolithic (AC/AC, n = 3), Reference (GC/GC, n = 2) and Ancestral (GA/GA, n = 7). Points and error bars represent estimated means and pointwise 95% confidence intervals from a model including all six diplotypes, adjusted for age, body mass index, sex and PAM p.S539W genotype status. Overall insulin profiles did not differ significantly across diplotypes (P = 0.317, Pillai’s trace).
